# Sexual orientation identity differences in DNA methylation-based measures of biological aging: a longitudinal cohort investigation from birth to young adulthood

**DOI:** 10.64898/2026.12.10.773029

**Authors:** Tyler D. Harvey, Hung Pham, John E. Pachankis, Kieran J. O’Donnell

## Abstract

Although sexual minority populations experience elevated health risks, little is known about when underlying biological differences emerge. Using data from the Avon Longitudinal Study of Parents and Children, we examined sexual orientation identity differences in DNA methylation (DNAm)-based measures of biological aging from birth through young adulthood and 93 circulating inflammatory proteins in young adulthood. No significant differences in DNAm-based biological age were observed at birth or during childhood. During adolescence, group differences emerged with higher biological age estimates observed in sexual minority participants versus heterosexual participants (PhenoAge: 1.16 years [95% CI: 0.22 to 2.09, p = 0.015]; GrimAgeV2: 0.65 years [95% CI: 0.09 to 1.20, p = 0.023]). In young adulthood, 15 inflammatory proteins were elevated among sexual minority participants. These findings highlight adolescence and young adulthood as important developmental periods for identifying emergent differences in DNAm-based biological aging and inflammatory processes associated with sexual orientation identity.

## Introduction

Sexual minority populations experience persistent and wide-ranging health disparities, including elevated rates of mental health disorders, some chronic physical conditions, and premature mortality.^1–3^ These disparities have largely been interpreted through psychosocial frameworks, such as the minority stress theory, which posit that stigma-related stressors and their sequelae erode health over time.^4,5^ Despite an extensive body of literature documenting these social stressors as shaping sexual minority people’s health, the mechanisms through which such experiences become biologically embedded remain understudied.^6^ A critical unanswered question concerns whether the cumulative burden of stigma alters physiological aging processes in ways that contribute to this population’s elevated morbidity and mortality.

Emerging evidence suggests that stigma-related stressors affecting sexual minority individuals can alter fundamental neuroendocrine and immune processes involved in stress and inflammatory regulation.^7–10^ For example, studies have linked perceived discrimination and family rejection with dysregulation of the hypothalamic-pituitary-adrenal (HPA) axis and elevated inflammatory signaling.^7,10^ Conversely, protective factors, such as greater family support, seem to attenuate this physiological response.^8^ Recent work further suggests that the inflammatory burden upon sexual minorities may contribute to disparities in poor mental health.^9^ This research, however, remains limited to specific developmental periods (e.g., young adulthood) and narrowly focus on acute biomarkers (i.e., cortisol, C-reactive protein [CRP]) rather than multisystem indicators of cumulative physiological ‘wear and tear.’

Genome-wide DNA methylation (DNAm)-based measures of biological aging represent a promising integrative mechanism for understanding population health disparities.^11^ DNAm-based aging biomarkers capture multisystem and cumulative physiological decline, predicting morbidity and mortality beyond traditional risk factors.^12,13^ In response to social and environmental stressors, DNAm can be dynamically regulated via neuroendocrine and inflammation associated signaling pathways leading to acute and long-term changes in genome function.^14–16^ This process makes DNAm measures a logical candidate mechanism through which stigma-related exposures may become biologically embedded over time.^17,18^ Conceptual models of cumulative adversity, including embodiment,^19^ allostatic load,^20^ weathering,^21^ and the conserved transcriptional response to adversity,^22^ argue that exposure to chronic social stress can recalibrate immune and neuroendocrine function leading to accelerating biological aging.^23–25^ For example, evidence from the Black Women’s Health Study found that participants’ higher perceived racism was associated with accelerated aging across multiple DNAm-based biomarkers of aging.^24^

Sexual minority individuals may face multiple, compounding stigma-related stressors from childhood onwards, including identity concealment, anticipated rejection, and lack of acceptance from family and community.^26,27^ In fact, emerging evidence directly links sexual minority status and stigma-related stressors to accelerated biological aging.^28–30^ For example, a pilot study of bisexual women found that internalized homonegativity and anti-bisexual experiences were associated with greater DNAm age acceleration.^30^ Similarly, a large cohort analysis found shorter telomere length—a widely used measure of cellular aging—among gay men compared to heterosexual men.^29^ Another study among sexual minority men living with HIV found that greater stigma-related stress was correlated with DNAm measures of biological aging, shorter leukocyte telomere length, and naive T-cells depletion.^28,29^ While these studies provide important initial evidence that sexual minority status and related stress may influence biological hallmarks of aging, existing evidence relies on adult samples and biological measurements collected after sexual identity development and early, and potentially prolonged, exposure to stigma-related stressors. The present study extends this work by assessing the potential developmental origins of accelerated biological aging in minority populations leveraging a population-based cohort that provides DNAm-based measures of biological aging from birth to early adulthood.^31–38^

Broadly, we consider two mechanistic pathways through which sexual minority populations may reveal accelerated biological aging. First, cumulative exposure to stigma-related stress and stigma once sexual identity develops may accelerate biological aging, consistent with a life course model of minority stress.^9,39^ Under this scenario, differences in biological aging between these two populations would potentially be observed only starting at adolescence and into young adulthood—a period during which sexual identity developmental milestones and minority stress are most likely to occur and can be accompanied by negative coping mechanisms such as substance use.^40^ Alternatively, the neurohormonal theory of sexual orientation argues that exposure to stressful life events during pregnancy could alter levels of stress and sex hormones, which have organizing effects on fetal neurodevelopment of consequence for both sexual behavior and biological aging.^41–44^ Under this theory, sexual orientation differences in biological aging might even exist from birth. Distinguishing between these pathways requires longitudinal biological data from birth onwards.

The present study addresses several methodological gaps in existing literature by leveraging longitudinal data from a large, population-based cohort to test sexual orientation differences in DNAm-based measures of biological aging across four developmental periods: birth, childhood (ages 7-9 years), adolescence (ages 15-17 years), and young adulthood (age 24 years). As such, this study aims to explore the timing of the emergence of the sexual orientation disparity in biological aging, thereby providing insights into the origins of health disparities affecting this population.

## Results

### Sample characteristics of included participants from the Avon Longitudinal Study of Parents and Children (ALSPAC)

Participants from ALSPAC reported their sexual orientation identity at three separate time points (ages 15, 21, and 24 years old); a participant was classified as ever sexual minority if they identified as sexual minority at any one of these time points. At birth, DNAm data were available for 782 heterosexual identified participants (93.7%) and 53 sexual minority identified participants (6.3%). During childhood (ages 7-9 years old), the sample included DNAm data from 955 identified as heterosexual (93.7%) and 64 participants identified as ever sexual minority (6.3%), of whom 32 (50%) of the sexual minority individuals identified as female and 32 (50%) as male. During adolescence (ages 15-17 years old), the sample included DNAm data from 2,355 heterosexual participants (93.6%) and 160 ever sexual minority participants (6.4%), of whom 83 (52%) were female and 77 (48%) were male. In young adulthood (age 24 years old), DNAm data were available for 734 participants identified as heterosexual (93.0%) and 55 identified as ever sexual minority (7.0%), of whom 19 (35%) were female and 36 (65%) were male. Chronological age, as expected, was comparable across sexual orientation groups within each assessment period (**Table 1**).

**Table 1.** Characteristics of ALSPAC participants by sexual orientation identity group.

| **Study Time/Developmental Period** | **Assay** | **Sexual Orientation Group** | **N** | **Female, n (%)** | **Male, n (%)** | **Age, years, mean (standard deviation)** |
|---|---|---|---|---|---|---|
| Birth | DNAm, cord blood | Heterosexual | 782 | 410 (52%) | 372 (48%) | 39.5 (1.5)<sup>1</sup> |
|  |  | Sexual Minority | 53 | 25 (47%) | 28 (53%) | 39.6 (1.5)<sup>1</sup> |
| Childhood (7 – 9 years old) | DNAm, venous blood | Heterosexual | 955 | 498 (52%) | 457 (48%) | 7.7 (0.8) |
|  |  | Sexual Minority | 64 | 32 (50%) | 32 (50%) | 7.7 (0.8) |
| Adolescence (15 – 17 years old) |  | Heterosexual | 2,355 | 1,253 (53%) | 1,102 (47%) | 17.5 (0.8) |
|  |  | Sexual Minority | 160 | 83 (52%) | 77 (48%) | 17.6 (0.8) |
| Young Adulthood (24 years old) |  | Heterosexual | 734 | 367 (50%) | 367 (50%) | 24.4 (0.7) |
|  |  | Sexual Minority | 55 | 19 (35%) | 36 (65%) | 24.4 (0.8) |
| Young Adulthood (24 years old) | Olink, blood | Heterosexual | 2,555 | 1,649 (65%) | 906 (35%) | 24.5 (0.8) |
|  |  | Sexual Minority | 194 | 116 (60%) | 78 (40%) | 24.4 (0.8) |

<sup>1</sup> At birth, gestational age in weeks is provided.

### Differences in DNAm-based gestational age at birth by sexual orientation identity

We began by asking if individuals who later identified as a sexual minority showed an accelerated aging phenotype at birth. We used two of the most well-established biomarkers of gestational age developed using cord blood DNAm data (i.e., Bohlin251 and Knight clocks).There was no statistically significant difference in cord blood DNAm-estimated gestational age among sexual minority and heterosexual participants at birth (**Figure 1**).

**Figure 1.**
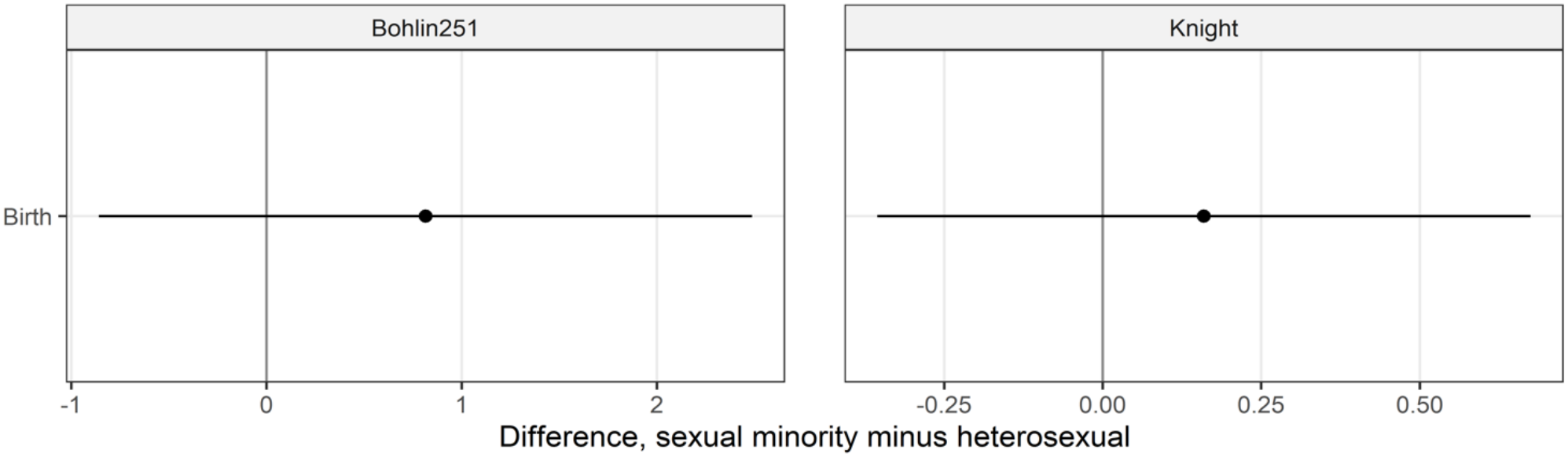
Differences in DNA methylation-based gestational age at birth by sexual orientation identity. Points represent the estimated differences in DNA methylation (DNAm)-based gestational age between sexual minority and heterosexual participants, with horizontal lines indicating 95% confidence intervals. Estimates were obtained from separate linear regression models adjusted for sex, gestational age at birth, and laboratory plate with differences expressed in days for Bohlin251 and weeks for Knight. Positive values indicate higher estimated DNAm-based gestational age among sexual minority participants.

### Sexual orientation differences in DNAm-based biological aging were most apparent during adolescence

During childhood (ages 7–9 years), no statistically significant differences were observed between sexual minority and heterosexual participants across the six DNAm-based biological aging measures (**Figure 2**). In contrast, during adolescence (ages 15–17 years), biological age estimates were significant higher in sexual minority participants. These differences were most apparent using biological age estimates from second generation epigenetic clocks trained to predict mortality risk (PhenoAge: 1.16 years [95% CI: 0.22 – 2.09; p=0.015]; GrimAgeV2: 0.65 years [95% CI: 0.09 – 1.20; p= 0.023]). Biological age estimates derived from SystemsAge, a third-generation epigenetic clock that captures aging across 11 different physiological systems, were also higher among sexual minority participants (difference: 1.55 years; 95% CI: -0.10 – 3.21; p=0.066). In young adulthood (age 24 years old), in a smaller sample size, group differences between sexual minority and heterosexual participants were directionally consistent but only estimates of biological age derived from the GrimAgeV2 biomarker approached statistical significance (difference: 0.96; 95% CI: -0.06 – 1.97; p= 0.064).

**Figure 2.**
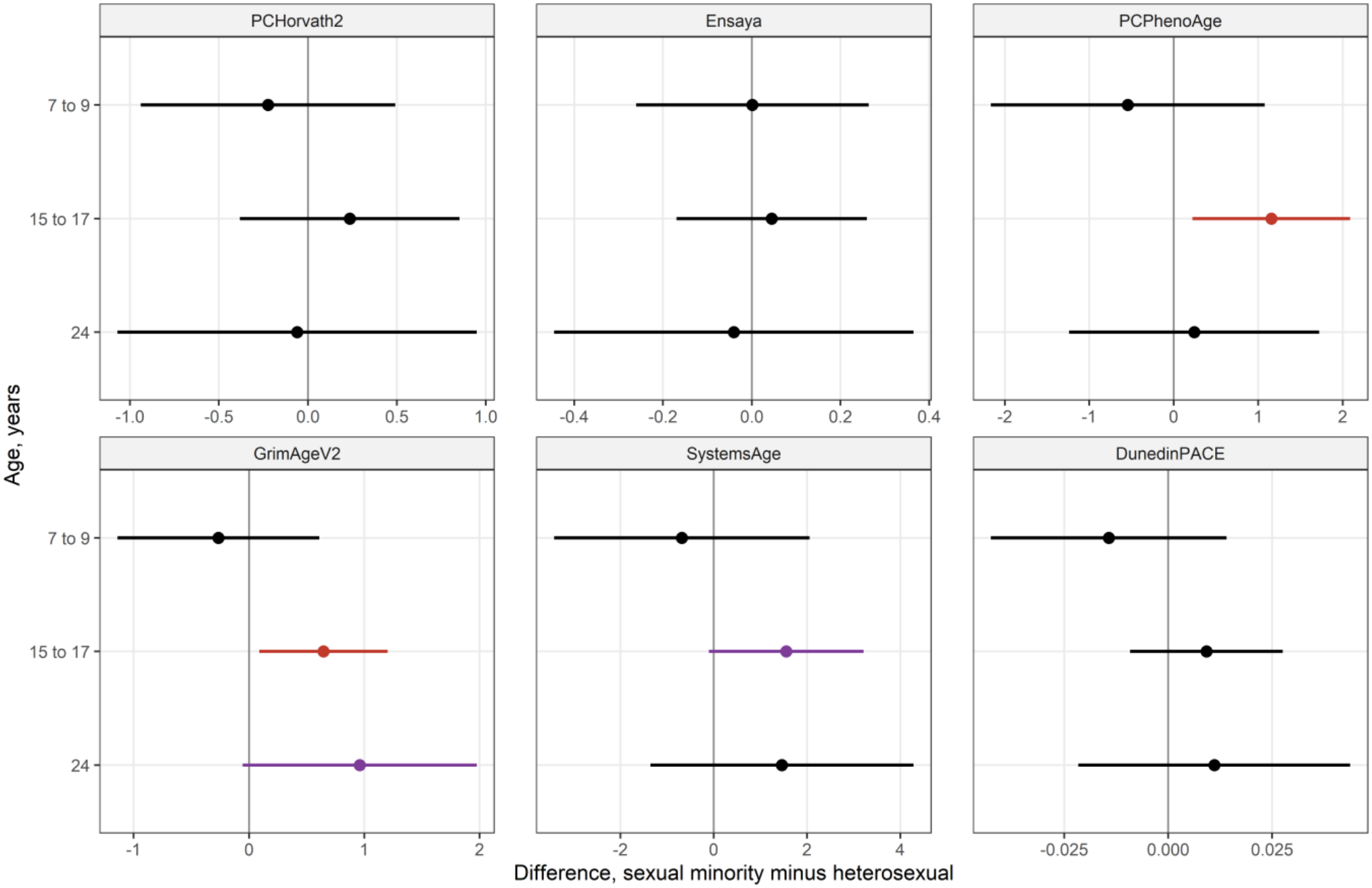
Differences in DNA methylation-based measures of biological aging by sexual orientation identity across childhood, adolescence, and young adulthood. Points represent estimated differences in six DNA methylation (DNAm)-based measures of biological aging between sexual minority and heterosexual participants at ages 7–9, 15–17, and 24 years, with horizontal lines indicating 95% confidence intervals. Estimates were obtained from separate linear regression models adjusted for sex, chronological age at sample collection, clinic (ages 7–9 and 15–17), and laboratory plate. Positive values indicate higher DNAm-based aging estimates among sexual minority participants compared to heterosexual participants. Differences are expressed in years for Horvath2, Ensaya, PhenoAge, GrimAgeV2, and SystemsAge, and in years of biological aging per year for DunedinPACE. Red denotes p < 0.05; purple denotes p < 0.1.

### Sexual minority participants had higher DNAm-estimated cystatin C and smoking pack-years during adolescence

Next, we sought to identify the source of group differences in composite measures of DNAm biological aging (i.e., GrimAgeV2 and SystemsAge) by examining their constituent component scores (**Figure 3-4**). For GrimAgeV2, at ages 15-17 years, sexual minority participants had statistically significant higher DNAm-estimated cystatin C (difference: 5,674; 95% CI:1,351-9,997; p=0.01), a biomarker of kidney function. The largest group difference was observed between sexual minority and heterosexual participants was based on DNAm-estimated smoking pack years (difference: 1.33; 95% CI: 0.40 – 2.26: p=0.005). Though not reaching statistical significance in young adulthood (age 24 years old), DNAm-estimated CRP levels, a marker of systemic inflammation, were higher among sexual minority individuals (difference: 0.115; 95%CI:-0.003-0.234; p=0.057).

**Figure 3.**
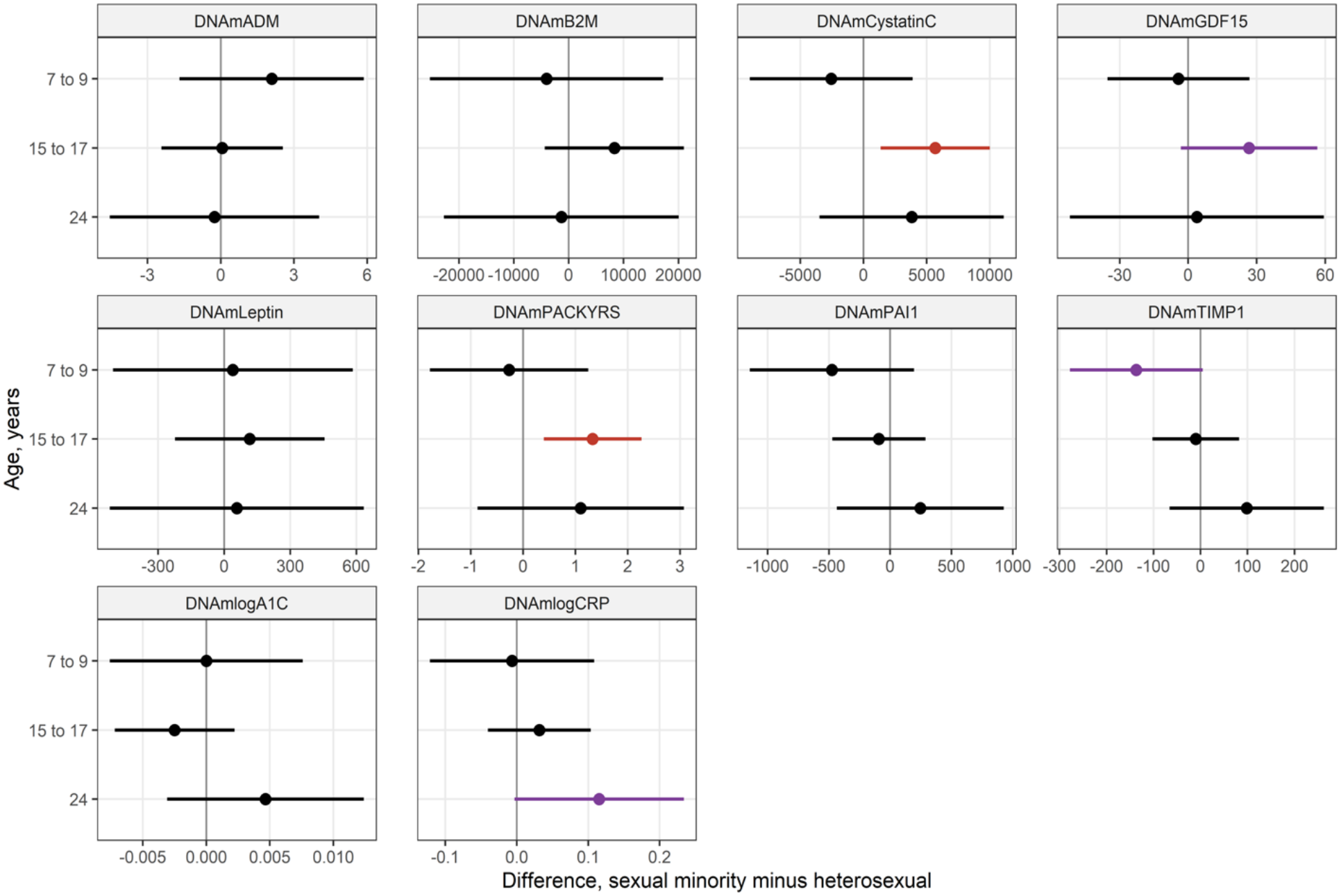
Differences in GrimAgeV2 DNA methylation-based components by sexual orientation identity across childhood, adolescence, and young adulthood. Points represent estimated differences in DNA methylation (DNAm)-based components of GrimAgeV2 between sexual minority and heterosexual participants at ages 7–9, 15–17, and 24 years, with horizontal lines indicating 95% confidence intervals. Ten components of GrimAgeV2, including methylation estimates of seven plasma proteins, of smoking pack-years, and log of CRP and HbA1c, each in its own units. Estimates were obtained from separate linear regression models adjusted for sex, chronological age at sample collection, clinic (for ages 7–9 and 15–17), and laboratory plate. Positive values indicate higher component estimates among sexual minority participants. Red denotes p < 0.05; purple denotes p < 0.1.

### Sexual minority participants had higher DNAm-based aging estimates across several physiological systems during adolescence

SystemsAge is derived from 11 system-specific component scores. During adolescence (ages 15-17 years), sexual minority participants had higher DNAm-based estimates for the blood, brain, inflammation, immune, kidney, and liver systems compared to heterosexual participants (all p ≤ 0.05; **Figure 4**).

**Figure 4.**
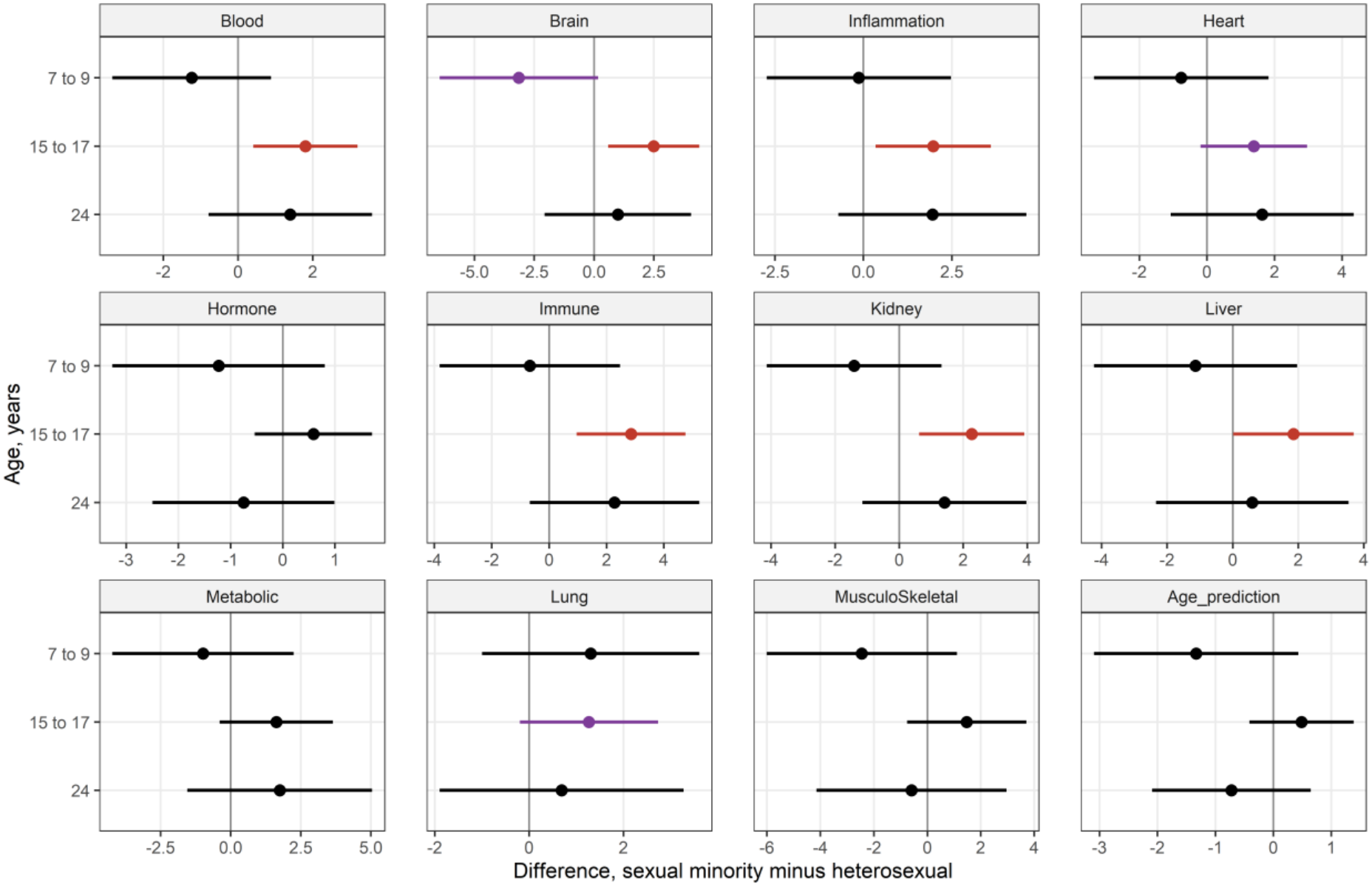
Differences in DNA methylation-based SystemsAge components by sexual orientation identity across childhood, adolescence, and young adulthood. Points represent estimated differences in eleven physiological system-specific DNA methylation (DNAm)-based biological aging measures and a combined age prediction sexual minority and heterosexual participants at ages 7-9, 15-17, and 24 years, with horizontal lines indicating 95% confidence intervals. Estimates were obtained from separate linear regression models adjusted for sex, chronological age at sample collection, clinic (for ages 7-9 and 15-17), and laboratory plate. Positive values indicate higher DNAm-based estimates among sexual minority participants, and differences are expressed in years. Red denotes p < 0.05; purple isdenotes p < 0.1.

### Sexual minority participants had higher levels of 15 circulating inflammatory proteins in young adulthood

Our analyses of GrimAgeV2 and SystemsAge components converged on a proinflammatory phenotype in sexual minority individuals. To assess this more directly, we examined 92 inflammatory biomarkers in plasma samples collected from ALPSAC participants at age 24 years.^45^ Proteomic data (Olink Inflammation panel) were available for 194 participants who identified as sexual minority (7.1%) and 2,555 who identified as heterosexual (92.9%).

Fifteen circulating inflammatory proteins were significantly higher among sexual minority participants compared to heterosexual participants after correction for multiple testing using the Benjamini–Hochberg procedure (**Figure 5**).^46^ Among these proteins, fibroblast growth factor 21 (FGF12), a peptide hormone that regulates energy homeostasis, showed the largest group differences while interleukin-6 (IL-6), a pro-inflammatory cytokine, was also higher among sexual minority participants by a difference of 0.199 NPX (95% CI: 0.084-0.313; q = 0.010).^47^

**Figure 5.**
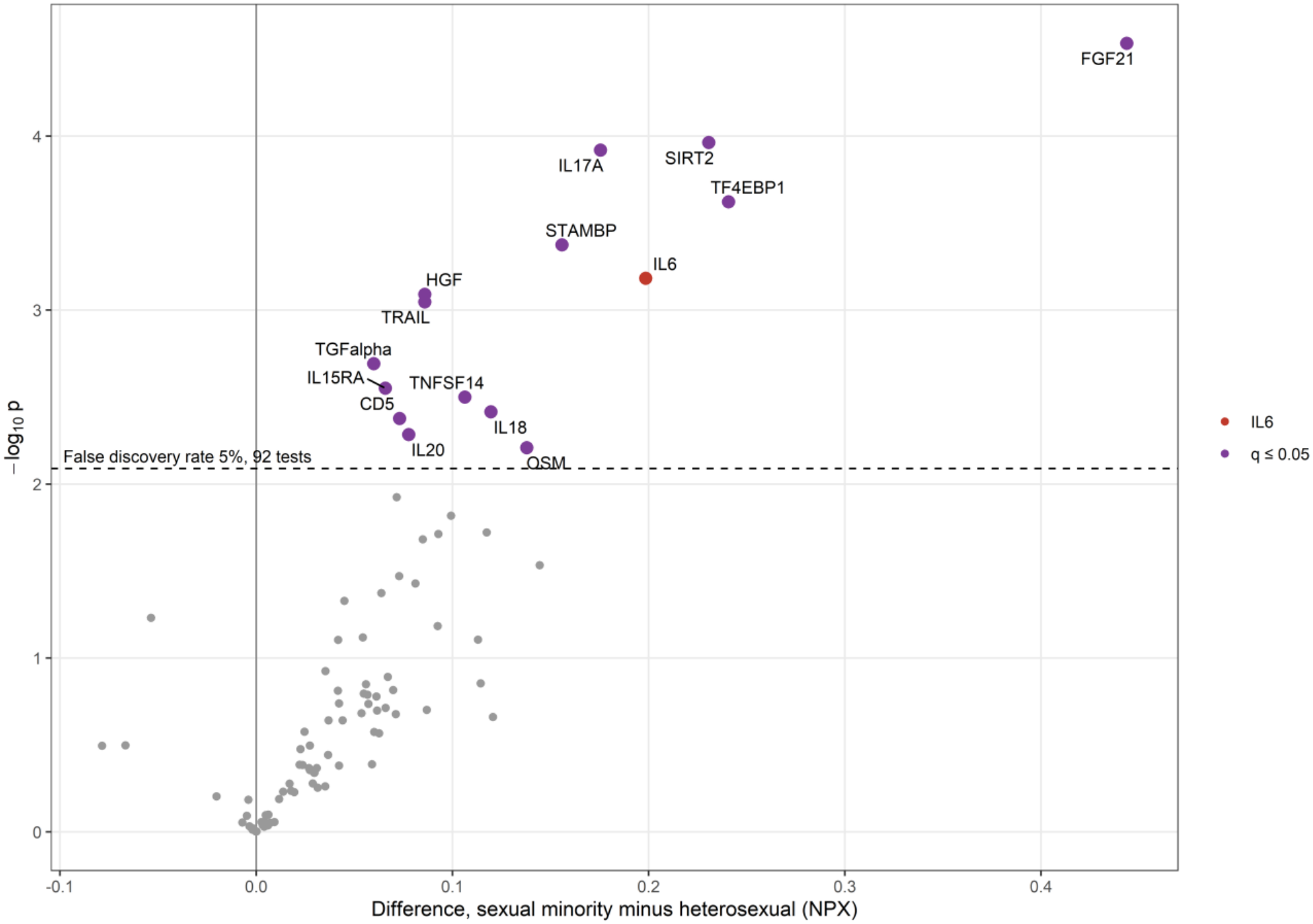
Differences in circulating inflammatory proteins by sexual orientation identity in young adulthood. Each point represents a protein with the difference between sexual minority (n=194) and heterosexual (n=2,555) groups on the x-axis and the negative log10 transformation of its p-value on the y-axis. Estimates obtained from separate linear regression models adjusted for sex and chronological age. Olink protein differences are expressed in normalized protein expression (NPX) units. The dashed horizontal line indicates the Benjamini-Hochberg false discovery rate threshold of 5% across the 92 tests. Purple points indicate proteins meeting this threshold. Positive values indicate higher circulating protein concentrations among sexual minority participants compared to heterosexual participants.

### Sexual orientation differences in DNAm-based biological aging were robust to heteroskedasticity

Considering the expected differences in sample sizes between heterosexual and sexual minority groups, we sought to determine if unequal variance between groups (i.e., heteroscedasticity) may account for the observed group differences in biological age. Heteroskedasticity was calculated using Levene’s test on DHARMa-scaled residuals.^48^ Although evidence of heteroskedasticity was observed for some DNAm-based measures of biological aging, results using heteroskedasticity-consistent (HC3) standard errors, which are robust to violations of the constant variance assumptions, were consistent with results of the primary analyses (**Supplementary Tables 1-4**).

## Discussion

In this large, prospective cohort study, we examined differences in DNAm-based measures of biological aging by sexual orientation identity from birth through young adulthood. Across multiple DNAm-based biological aging algorithms, we found little evidence of consistent differences of DNAm biological aging between sexual minority and heterosexual participants at birth, during childhood, or during young adulthood. However, during adolescence, sexual minority participants had higher PCPhenoAge and GrimAgeV2 compared to heterosexual participants. We further found differences between these two groups within several components of GrimAgeV2 and SystemsAge with sexual minority individuals exhibiting higher levels of DNAm-based estimates of smoking pack-years and cystatin C and aging across several physiological systems. Further, in young adulthood, sexual minority participants had higher circulating levels of 15 inflammatory proteins after correction for multiple testing, including IL-6. Together, these findings suggest that sexual orientation identity differences in biological processes associated with later-life health may be detectable during adolescence and young adulthood, although the patterns varied across biomarkers and developmental periods.

Our findings contribute to a small but growing literature examining differences between sexual orientation groups in biological outcomes.^6,28–30^ Our results align with recent research from the Coronary Artery Risk Development in Young Adults (CARDIA) cohort that reported higher intrinsic epigenetic age acceleration, a measure derived from the Horvath clock, among sexual and gender minority participants aged 37 – 55 years.^49^ Although previous studies have found sexual minority status to be associated with elevated risks of depression, anxiety, substance use, and cardiovascular disease risk factors,^4,50,51^ no research has examined whether these disparities are reflected in DNAm-based biomarkers of biological aging from birth into young adulthood. By identifying differences in DNAm-based measures of biological aging as early as adolescence, our findings emphasize this developmental period as a potential inflection point in health disparities associated with sexual orientation.

Notably, the differences observed during adolescence were concentrated in PCPhenoAge and GrimAgeV2, two DNAm-based measures developed to capture physiological processes associated with morbidity and mortality rather than to predict chronological age alone.^35,36^ Sexual minority participants had higher DNAm-estimated smoking pack-years and cystatin C (a biomarker used to assess kidney function) derived from the GrimAgeV2 clock components during adolescence. The difference in the smoking-associated component is consistent with known elevated tobacco use among sexual minority populations.^52^ Across adolescence and young adulthood, sexual minority individuals are more likely than heterosexual individuals to initiate smoking, smoke regularly, and experience nicotine dependence.^53,54^ Previous research has shown that these disparities are closely linked to minority stress experiences (e.g., stigma exposure, discrimination, and social exclusion).^55,56^ To our knowledge, no study has reported differences in circulating cystatin C by sexual orientation identity differences. However, several studies have documented elevated cystatin C among individuals at risk of developing or with depression, which occurs more frequently in sexual minority individuals.^57–59^ Though speculative, these findings suggest that there may be a possible connection between psychological distress and DNAm-estimated cystatin C. Additionally, although the composite SystemsAge measure did not differ significantly between groups, sexual minority participants had higher DNAm-based estimates for several physiological systems during adolescence, including the immune and inflammation subcomponents. Together, our results suggest that sexual orientation-related differences in biological aging measures may reflect both behavioral risk exposures (e.g., smoking, alcohol) and broader immune and inflammatory processes. More broadly, these findings align with life course models of embodiment, which suggest that social experiences become incorporated into biological systems over time.^19^

Our post-hoc analysis of protein expression provides additional evidence of biological differences in inflammation processes by sexual orientation identity in young adulthood. At age 24, sexual minority participants had higher circulating levels of 15 inflammatory proteins after controlling the false discovery rate at 5%, including IL-6, fibroblast growth factor 21 (FGF21), sirtuin 2 (SIRT2), and several other proteins involved in immune signaling and inflammatory responses. These findings cohere with previous evidence linking chronic psychosocial stress to immune dysregulation and inflammation among sexual minority individuals.^60,61^ For example, sexual minority individuals (n=81) in the Midlife in the United States Study had higher IL-6 levels than heterosexual individuals, with this association being partially mediated through experiences of perceived discrimination.^10^ However, no research has focused on differences in circulating FGF21 and SIRT2 by sexual orientation identity status. FGF21 is a liver-derived hormone involved in metabolic processing and nutrient regulation, with previous studies reporting elevated circulating FGF21 concentrations being associated with both behavioral exposures and health conditions concentrated among sexual minority populations, including smoking, alcohol consumption, and major depression disorder.^62,63^ SIRT2, , is an intracellular enzyme involved in regulating cellular metabolism, oxidative stress response, and inflammatory signaling, including the regulation of NF-kB and the NLRP3 inflammasome.^64,65^ While its role in inflammation is context-dependent, altered SIRT2 activity has been implicated in several disease processes, including neurodegenerative disorders and cancer.^66^ Together, these findings raise the possibility that elevated FGF21 and SIRT2 among sexual minority participants may reflect broader metabolic and cellular stress-response processes.

Our findings may provide insight into the developmental timing through which sexual orientation-related differences in biological aging and thus health disparities may emergence. We initially hypothesized two potential pathways linking sexual minority status to biological aging: a life-course pathway in which exposure to stigma-related stress related to a sexual minority identity contributes to sexual orientation differences in biological aging starting around adolescence and an early-life pathway in which prenatal exposures contribute to these differences theoretically from birth.^9,39,67–69^ The absence of differences in any of our measures at birth and during childhood combined with the emergence of differences in PCPhenoAge and GrimAge during adolescence and then elevated levels of inflammatory proteins during young adulthood provide support for the life-course stress pathway. The lack of statistically significant difference group differences in DNAm-based measures of biological age (despite directionally consistent associations and estimates) in young adulthood is likely explained by the smaller sample size available for analysis at this timepoint. A strong body of evidence positions adolescence as a particularly sensitive period for sexual minority individuals, given their identity-targeted social stress exposure during this period.^70,71^ Altogether, though our findings do not rule out prenatal developmental influences, they suggest that pro-aging biological differences may be more strongly shaped by social and behavioral experiences during and after adolescence, when sexual identity formation, disclosure, and related minority stress processes become most salient.

Results of this study must be interpreted in light of its limitations. First, the number of participants identifying as sexual minorities may have limited our statistical power to detect significant effects (as observed in young adulthood). Second, although DNAm-based measures were assessed at multiple developmental periods, a notable strength of this study, to maximize our sample size, we conducted analyses separately per timepoint, which precluded an analysis of within-person changes in DNAm biological aging. Relatedly, the protein expression and DNAm analyses were conducted in different analytic samples, limiting our ability to determine whether the inflammatory differences observed in young adulthood correspond to the DNAm-based biological aging differences observed during adolescence. Third, the available DNAm-based measures used in the study were largely developed and validated in adult populations, pointing to the need to develop valid measures across development.^72^ Fourth, while the smoking-associated component of GrimAgeV2 captures methylation signatures associated with smoking-related processes, it is not a direct measure of tobacco exposure, and we are thus unable to determine whether observed differences reflect smoking behavior alone or similar physiological processes related to other social and behavioral risk factors.^73,74^ Finally, sexual orientation identity and its disclosure can change across the life-course, especially for adolescents and young adults.^75^ Our classification of sexual minority individuals as those who indicated a sexual minority identity at any of the assessed periods attempted to capture a broad segment of the potentially sexual minority population. However, future within-person treatment of these fluctuations and their association with biological outcomes require larger sample sizes than available here.

Despite these limitations, this study is the first to examine sexual orientation identity differences in DNAm-based measures of biological aging from birth to young adulthood. Future research is needed to replicate and extend these findings, particularly in larger longitudinal cohorts with greater representation of sexual minority populations across development, especially among sexual minority subgroups (i.e., gay men, bisexual individuals, lesbian women). Second, future studies should investigate the biological, behavioral, and social mechanisms linking sexual minority identity to biological aging processes. While a strength of this current study is the combination of DNAm data with protein expression data that revealed elevated expression of several pro-inflammatory proteins, future studies should integrate repeated assessments of minority stress exposures with multi-omics approaches to identify and understand when in development stigma may become biologically embedded and through which pathways it contributes to health disparities across the life course. Future research is also needed to identify protective factors, such as social support, affirming health care access, and protective legal environments, that may promote healthy biological aging among this population and reverse or attenuate accelerated pro-aging biological processes.

## Methods

### Study Population

Data for this study come from the Avon Longitudinal Study of Parents and Children (ALSPAC), a prospective birth cohort (http://www.bris.ac.uk/alspac).^76–79^ Pregnant women resident in Avon, United Kingdom (UK) with expected dates of delivery between 1^st^ April 1991 and 31^st^ December 1992 were invited to take part in the study. The initial number of pregnancies enrolled was 14,451, and 13,988 children who were alive at 1 year of age. When the oldest children were approximately 7 years of age, an attempt was made to bolster the initial sample with eligible cases who had failed to join the study originally. As a result, the total sample size for analyses using any data collected after the age of seven is therefore 15,447 pregnancies. Of these, 14,901 children were alive at 1 year of age. A subsample of 1,018 mother-child dyads had DNA methylation measured using the Infinium HumanMethylation450 BeadChip as part of the Accessible Resources for Integrated Epigenomic Studies (ARIES).^80^ The present analyses use available data on children with at least one DNA methylation (DNAm) biospecimen from cord blood at birth or venous blood samples at ages 7, 9, 15, and 24 years old.

Study data were collected and managed using REDCap electronic data capture tools hosted at the University of Bristol.^81^ REDCap (Research Electronic Data Capture) is a secure, web-based software platform designed to support data capture for research studies. Please note that the study website contains details of all the data that is available through a fully searchable data dictionary and variable search tool: https://www.bristol.ac.uk/alspac/researchers/our-data/.

Ethical approval for the study was obtained from the ALSPAC Ethics and Law Committee and the Local Research Ethics Committees. Informed consent for the use of all data collected was obtained from participants following the recommendations of the ALSPAC Ethics and Law Committee at the time. Completion of paper or online questionnaires was considered written consent for the use of questionnaire data in research. For face-to-face assessments, verbal consent was generally obtained before data collection, although certain procedures required written consent. Biological samples were collected in accordance with the Human Tissue Act (2004), with specific Research Ethics Committee approval obtained for consent procedures at each collection wave. Written consent, including permission for future use of biological samples, was obtained from adult participants or parents of children, as appropriate. Ethical approval for the future use of biological samples was covered by ALSPAC’s Research Tissue Bank approval. All historical consents to retain biological samples were reviewed as part of the Tissue Bank approval process. Study participation was voluntary, participants were informed of the intended use of their data during each collection wave, and participants could contact the study team at any time to retrospectively withdraw consent for the use of their data or biological samples.

### Measures

#### Sexual orientation identity

Sexual orientation was self-reported at three time points: 1) at age 15 (median age 15.4 years), 2) at age 21 (median age 21.9 years), and 3) at age 24 (median age 23.8 years). At each timepoint, participants were asked, “Please choose the description that best fits how you think about yourself.” The response options were: “100% heterosexual,” “mostly heterosexual but also attracted to the same sex,” “bisexual (equally attracted to both sexes),” “mostly homosexual but also attracted to the opposite sex,” “100% homosexual,” “not sexually attracted to either sex,” or “not sure.” At the third timepoint, an additional option of “other” was added. At each timepoint, we categorized these responses as follows: 1) heterosexual individuals as those who selected “100% heterosexual” or “mostly heterosexual but also attracted to the same sex” and 2) sexual minority individuals as those selected “bisexual (equally attracted to both sexes),” “mostly homosexual but also attracted to the opposite sex,” or “100% homosexual.” Given that the other groupings likely capture a heterogeneous mix of sexual orientation experiences, we excluded responses of “not sexually attracted to either sex,” “not sure,” and “other.”^82^ Across all three timepoints, a participant was categorized as 1) ever sexual minority if they were classified as sexual minority at any wave and 2) heterosexual if they were classified as heterosexual at one or more waves and sexual minority at none. Those missing responses at all time points were excluded.

#### DNAm biomarker outcomes

Our outcome of interest was DNAm-based measures of biological aging at birth, childhood (ages 7-9 years), adolescence (ages 15-17 years), and young adulthood (age 24 years). Because some participants provided DNAm samples at multiple assessment periods or had samples processed using different arrays, we selected one sample per participant per developmental period. For participants with samples from both childhood clinics (ages 7 and 9 years old), the age 7 sample was prioritized to maintain a more consistent developmental time period across participants given that most participants only had a sample at this age. For participants with adolescent samples (ages 15 to 17) processed on both array types, the EPIC sample was prioritized because this array provides broader genome-wide coverage than the 450K array.

For cord blood at birth, we used two DNAm-based measures of gestational age: Bohlin251 a first-generation clock measured in days of 251 cystosine-phosphate-guanine (CpG) sites trained on ultrasound-estimated gestation age in 1068 newborns of the Norwegian Mother, Father, and Child Cohort Study (MoBa) and Knight, a first-generation clock measured in weeks of 148 CpGs trained on clinically estimated gestational age in 207 neonates across six cohorts.^31,83^ For time points 7-9, 15-17, and 24 years old, we included the following algorithms of biological aging based on DNAm data collected from venous blood samples: 1) two first-generation clocks (Horvath2, Ensaya),^33,34^ 2) three second-generation clocks (PhenoAge, GrimAgeV2, SystemsAge),^35–37^ and 3) one third generation clock (DunedinPace).^84^ First-generation measures included 1) Horvath2, a Skin and Blood clock trained to predict chronological age, and 2) Ensaya, a measure developed for adolescents and young adults aged 12–25 years that averages predictions from three blood-based clocks (cAge, GarmaYoung, and PAYA).^33,34^ Second-generation measures included 1) PCPhenoAge, a clock trained to predict a mortality-related composite of chronological age and nine clinical biomarkers, 2) GrimAgeV2, which incorporates DNAm-based surrogates of plasma proteins, C-reactive protein, HbA1c, and smoking pack-years to predict mortality risk, and 3) SystemsAge, which integrates DNAm-based estimates of physiological functioning across 11 organ systems into a mortality-trained composite.^35,37^ We additionally examined the individual DNAm-based components of GrimAgeV2, including surrogates of seven circulating proteins (adrenomedullin (ADM), beta-2-microglobulin (B2M), cystatin C, growth differentiation factor 15 (GDF-15), leptin, plasminogen activator inhibitor 1 (PAI-1), and tissue inhibitor metalloproteinase 1 (TIMP-1)), C-reactive protein (CRP), hemoglobin A1c (HbA1c), and smoking pack-years. For SystemsAge, we examined DNAm-based aging estimates across 11 physiological systems: blood, brain, heart, hormone, immune, inflammation, kidney, liver, lung, metabolic, and musculoskeletal. Finally, DunedinPACE, a third-generation measure, estimates the pace of biological aging based on longitudinal changes in 19 biomarkers of physiological functioning measured between ages 26 and 45 years in the Dunedin Study.^84^ When possible, we employed a modified principal component (PC) approach to compute the following clocks: PCHorvath2 and PhenoAgePCPhenoAge.^85^ Such an approach improves reliability of such clocks and age acceleration measures by reducing technical noise and utilizing information from many CpG methylation sites.

For post-hoc analyses, we incorporated measures of 92 inflammatory proteins as assessed via fasting blood samples at age 24 with the Olink Target 96 Inflammation panel. Each is reported as normalized protein expression (NPX, Olink’s relative unit on a log2 scale), and values below a protein’s limit of detection were kept as reported.

#### Covariates

Chronological age and sex were included in all models, with chronological age being assessed at time of sample collection for DNAm-based biological aging outcomes and self-reported at clinic visit for Olink protein biomarker outcomes. Sex was determined by ALSPAC’s record of sex at birth. Clinic was included as a categorical covariate to distinguish between the two assessment clinics at ages 7-9 and ages 15-17; at age 24, samples were collected at a single clinic. We additionally adjusted for the 96-well assay plate as a categorical covariate to account for technical variation. Because each plate contained samples processed on only one array type, adjustment for plate at ages 15-17 also accounted for differences between the Illumina 450K and EPIC arrays. Participants missing a covariate were excluded from that respective model.

### Statistical Analysis

To evaluate differences in DNAm-based measures of biological aging by sexual orientation identity, we analyzed each DNAm measure cross-sectionally at birth, ages 7-9, 15-17, and 24 years old (**Table 1**). We fitted an ordinary least squares linear regression of each DNAm measure on sexual orientation identity, with heterosexual as the reference and adjusting for appropriate covariates described above. We report the adjusted difference between the sexual minority and heterosexual groups, in each clock’s units, with its 95% confidence interval (**Figures 2**). For GrimAgeV2 and SystemsAge, we also tested the association of each subcomponent with sexual orientation identity (**Figure 3 and 4**). As a sensitivity analysis, we calculated heteroskedasticity-consistent standard errors to assess the robustness of our findings (**Supplemental Tables 1-4**).

After observing sexual orientation identity differences in the immune and inflammation components of SystemsAge during adolescence (ages 15-17), we conducted post-hoc analyses of circulating inflammatory proteins in young adulthood (age 24; (**Figure 5**)). These analyses were meant to determine whether differences observed by DNAm-based measures of immune and inflammatory aging were reflected in circulating inflammatory protein levels as a complementary assessment of inflammatory processes. For each protein in our post-hoc analyses, we followed the same analytic approach as previously by fitting a linear regression on sexual orientation identity, with heterosexual as the reference, adjusted for age at the clinic and sex. Participants missing sexual minority status, age or sex were excluded in these analyses. We controlled the false discovery rate at 5% across the 92 tests (92 Olink proteins) applying the Benjamini-Hochberg procedure.^46^

All statistical tests were two-sided, and statistical significance was defined as p < 0.05. Analyses were conducted in R (version 4.6.1).

## Acknowledgments

We are extremely grateful to all the families who took part in this study, the midwives for their help in recruiting them, and the whole ALSPAC team, which includes data collection staff, data and administrations staff, technical managers and the technical staff with the Bristol Bioresource Laboratory, based within the University of Bristol.

## Data Availability Statement

The informed consent obtained from ALSPAC (Avon Longitudinal Study of Parents and Children) participants does not allow the data to be made available through any third-party-maintained public repository. Supporting data are available from ALSPAC on request under the approved proposal number, B4103. Full instructions for applying for data access can be found at http://www.bristol.ac.uk/alspac/researchers/access/. The ALSPAC study website contains details of all available data (http://www.bristol.ac.uk/alspac/researchers/our-data/).

