## Supplemental Materials for "Sexual orientation identity differences in DNA methylation-based measures of biological aging: a longitudinal cohort investigation from birth to young adulthood"

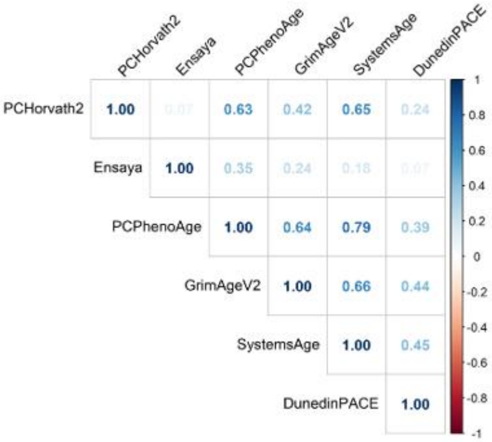


**A) Childhood (ages 7-9 years)**

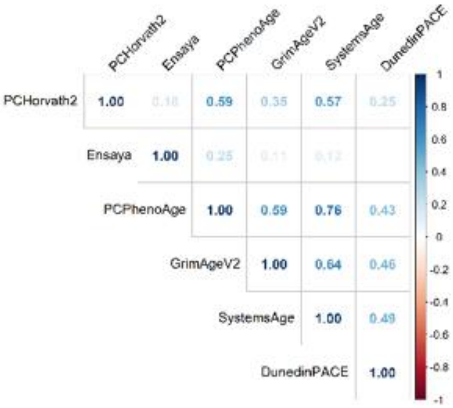


**B) Adolescence (ages 15-17 years)**

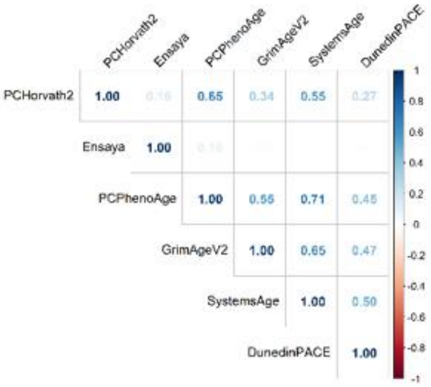


**C) Young adulthood (age 24 years)**

**Supplementary Figure 1. Correlations among DNA methylation-based measures of biological aging across developmental periods.** Pairwise correlations among six DNAm-based aging measures during (A) childhood (ages 7-9), (B) adolescence (ages 15-17), and (C) young adulthood (age 24). Correlation coefficients are displayed within each cell, with blue shading indicating positive correlations and red shading indicating negative correlations.

### Model diagnostics

We evaluated model fit using simulated residuals generated with the DHARMa R package (version 0.5.0; 250 simulations). Residual diagnostics included tests of uniformity (Kolmogorov-Smirnov test), outliers (binomial test), and deviations in conditional residual quantiles across fitted values (quantile regression). We additionally used Levene’s test to assess differences in residual variance across sexual orientation groups and technical variables, including assay plate, array type, and clinic, where applicable. Diagnostic p-values were not adjusted for multiple comparisons.

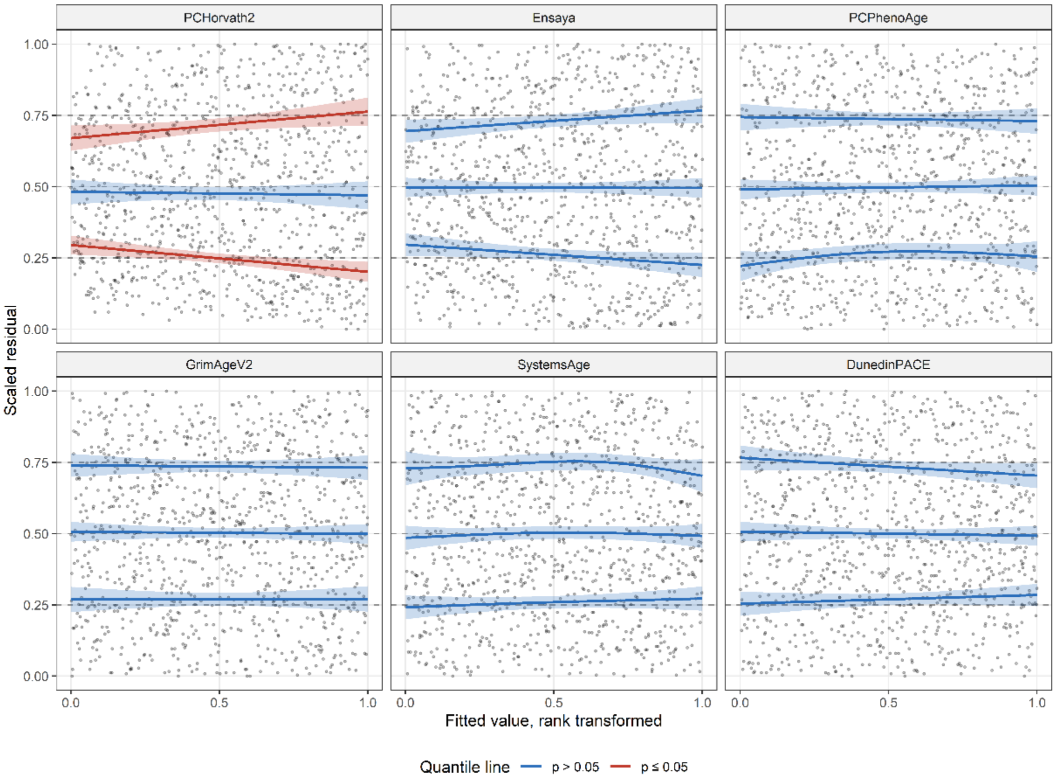


**Supplementary Figure 2.**

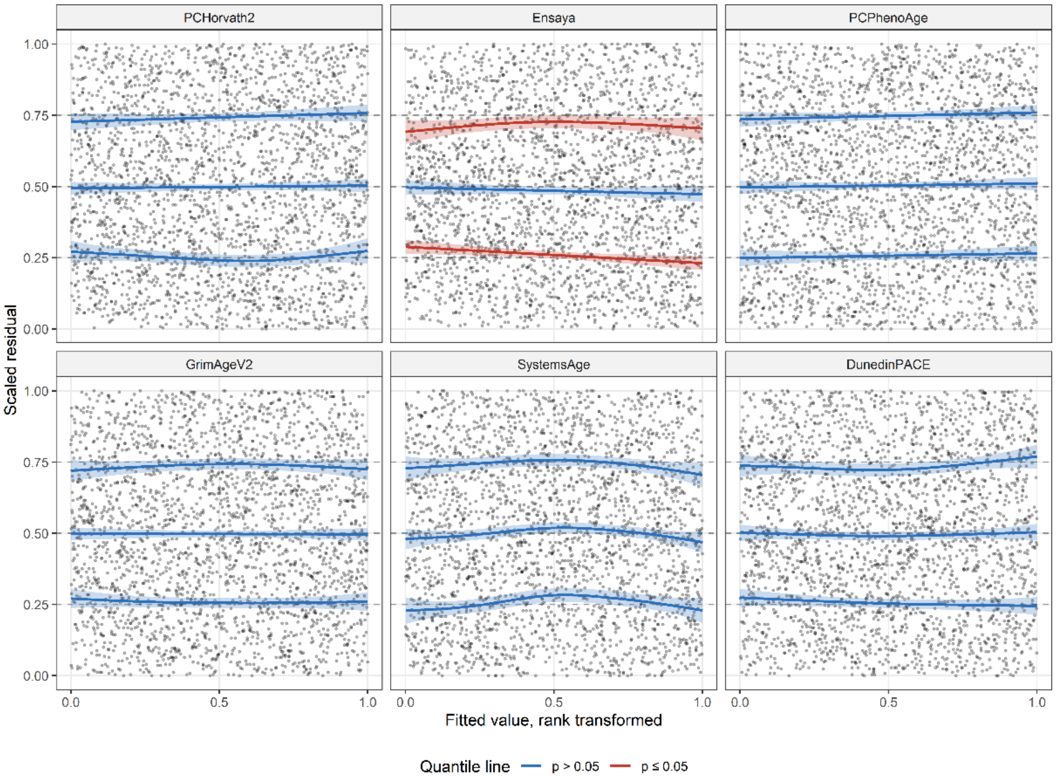


**Supplementary Figure 3.**

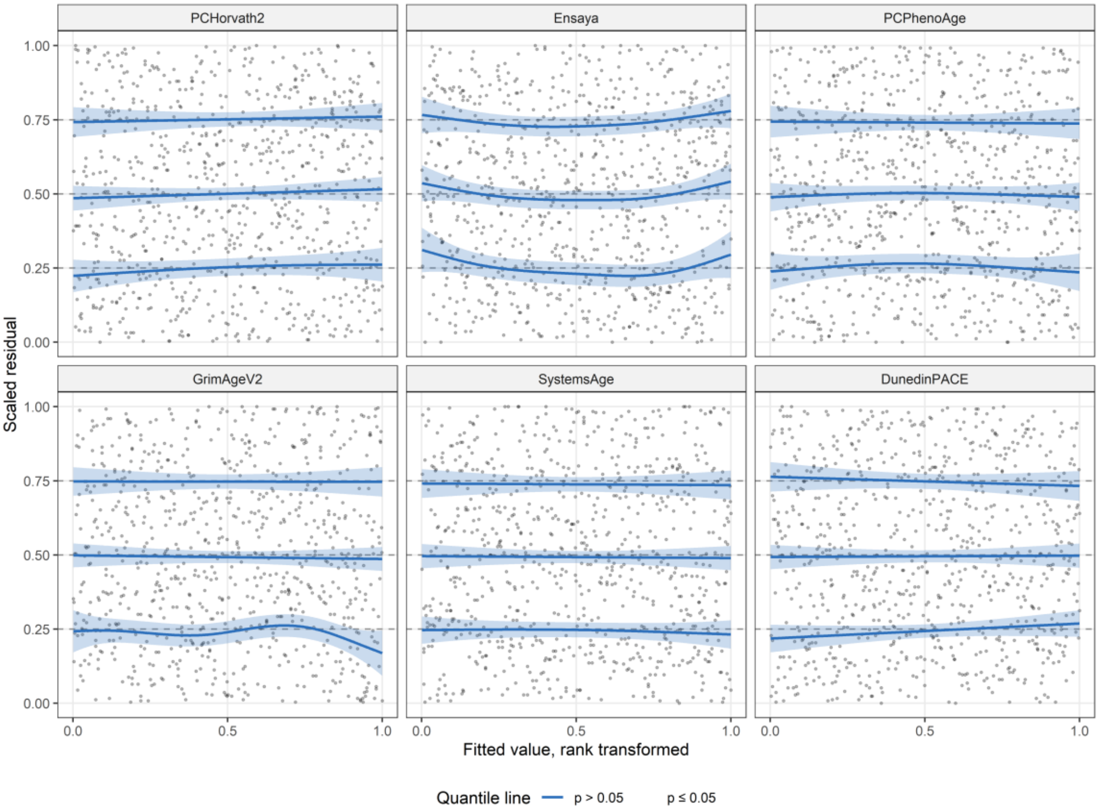


**Supplementary Figure 4.**

**Supplementary Figures 2-4. Residual diagnostics for DNA methylation-based biological aging models across developmental periods.** Simulated scaled residuals plotted against the rank of fitted values for each DNAm-based aging measure during childhood (ages 7-9; Figure 2), adolescence (ages 15-17; Figure 3), and young adulthood (age 24; Figure 4). Each point represents one participant. Solid lines indicate the estimated 25th, 50th, and 75th residual quantiles, with shaded 95% confidence bands. Red lines indicate quantiles that deviate significantly from their expected values ($p \leq 0.05$), represented by dashed lines.

**Supplementary Table 1. Model diagnostic tests for DNA methylation-based aging measures across developmental periods**

| Period / measure | Uniformity | Outliers | Quantiles | Group | Plate | Array | Clinic |
| --- | --- | --- | --- | --- | --- | --- | --- |
| **Childhood (ages 7-9 years)** | | | | | | | |
| PCHorvath2 | **0.033** | 0.72 | **0.011** | 0.45 | 0.87 | - | 0.61 |
| Ensaya | 0.11 | 0.37 | 0.15 | 0.89 | 0.99 | - | 0.41 |
| PCPhenoAge | 0.59 | 0.37 | 0.75 | 0.064 | 1.0 | - | **0.025** |
| GrimAgeV2 | 0.12 | 1.0 | 0.49 | 0.86 | 0.66 | - | **<0.001** |
| SystemsAge | 0.40 | 0.21 | 0.70 | 0.26 | 1.0 | - | 0.068 |
| DunedinPACE | **0.040** | 0.86 | 0.26 | 0.072 | 0.98 | - | 0.50 |
| **Adolescence (ages 15-17 years)** | | | | | | | |
| PCHorvath2 | 0.66 | 0.14 | 0.78 | 0.20 | 0.45 | 0.97 | 0.85 |
| Ensaya | **<0.001** | 0.74 | **<0.001** | 0.50 | 0.31 | 0.075 | **0.0100** |
| PCPhenoAge | 0.38 | 0.18 | 0.60 | 0.48 | 0.40 | 0.052 | 0.60 |
| GrimAgeV2 | 0.13 | 1.0 | 0.26 | 0.72 | **0.0012** | **<0.001** | **0.0049** |
| SystemsAge | 0.35 | **0.032** | 0.22 | 0.29 | 0.16 | 0.11 | 0.80 |
| DunedinPACE | 0.058 | 0.91 | 0.32 | 0.71 | 0.64 | 0.13 | 0.061 |
| **Young adulthood (age 24 years)** | | | | | | | |
| PCHorvath2 | 0.98 | 0.54 | 0.94 | 0.33 | 0.72 | - | - |
| Ensaya | 0.29 | 0.068 | 0.54 | 0.99 | **0.029** | - | - |
| PCPhenoAge | 0.61 | 0.84 | 0.89 | 0.84 | 0.80 | - | - |
| GrimAgeV2 | 0.22 | 0.84 | 0.83 | 0.62 | 0.24 | - | - |
| SystemsAge | 0.24 | 0.31 | 0.86 | 0.40 | 0.98 | - | - |
| DunedinPACE | 0.73 | 0.84 | 0.90 | 0.91 | **0.0043** | - | - |

**Supplementary Table 2. Sensitivity analyses of differences in DNAm-based measures of biological aging by sexual orientation identity using heteroskedasticity-consistent (HC3) standard errors.**

| DNAm-based measures | Sample size | | Adjusted difference | Conventional standard errors | | Heteroskedasticity-consistent (HC3) standard errors | |
| --- | --- | --- | --- | --- | --- | --- | --- |
| | **Heterosexual** | **Sexual minority** | | **95% confidence interval** | **p-value** | **95% confidence interval** | **p-value** |
| **Birth** | | | | | | | |
| Bohlin251 | 782 | 53 | 0.81 | -0.86-2.49 | 0.34 | -1.01-2.64 | 0.38 |
| Knight | 782 | 53 | 0.16 | -0.36-0.67 | 0.54 | -0.29-0.61 | 0.49 |
| **Childhood (ages 7-9 years)** | | | | | | | |
| PCHorvath2 | 955 | 64 | -0.22 | -0.94-0.49 | 0.54 | -0.93-0.48 | 0.53 |
| Ensaya | 955 | 64 | 0.00 | -0.26-0.26 | 0.99 | -0.27-0.28 | 0.99 |
| PCPhenoAge | 955 | 64 | -0.54 | -2.16-1.08 | 0.51 | -2.11-1.02 | 0.50 |
| GrimAgeV2 | 955 | 64 | -0.27 | -1.14-0.61 | 0.55 | -1.24-0.71 | 0.59 |
| SystemsAge | 955 | 64 | -0.69 | -3.42-2.05 | 0.62 | -3.63-2.25 | 0.65 |
| DunedinPACE | 955 | 64 | -0.014 | -0.043-0.014 | 0.32 | -0.042-0.014 | 0.32 |

| | | | | | | | |
|---|---|---|---|---|---|---|---|
| **Adolescence (ages 15-17 years)** | | | | | | | |
| PCHorvath2 | 2,355 | 160 | 0.23 | -0.38-0.85 | 0.46 | -0.43-0.90 | 0.49 |
| Ensaya | 2,355 | 160 | 0.05 | -0.17-0.26 | 0.68 | -0.17-0.26 | 0.68 |
| PCPhenoAge | 2,355 | 160 | 1.16 | 0.22-2.09 | **0.015** | 0.21-2.10 | **0.017** |
| GrimAgeV2 | 2,355 | 160 | 0.65 | 0.09-1.20 | **0.023** | 0.10-1.19 | **0.020** |
| SystemsAge | 2,355 | 160 | 1.55 | -0.10-3.21 | 0.07 | -0.14-3.25 | 0.07 |
| DunedinPACE | 2,355 | 160 | 0.009 | -0.009 - 0.028 | 0.32 | -0.010-0.028 | 0.34 |
| **Young adulthood (age 24 years)** | | | | | | | |
| PCHorvath2 | 734 | 55 | -0.06 | -1.07-0.95 | 0.91 | -1.12-1.00 | 0.91 |
| Ensaya | 734 | 55 | -0.04 | -0.45-0.36 | 0.84 | -0.45-0.37 | 0.85 |
| PCPhenoAge | 734 | 55 | 0.24 | -1.24-1.72 | 0.75 | -1.22-1.70 | 0.74 |
| GrimAgeV2 | 734 | 55 | 0.96 | -0.06-1.97 | 0.06 | -0.19-2.11 | 0.10 |
| SystemsAge | 734 | 55 | 1.46 | -1.36-4.28 | 0.31 | -1.39-4.31 | 0.31 |
| DunedinPACE | 734 | 55 | 0.011 | -0.022 - 0.044 | 0.51 | -0.020 -0.042 | 0.48 |

**Supplementary Table 3. Sensitivity analyses of differences in individual components of GrimAgeV2 by sexual orientation identity using heteroskedasticity-consistent (HC3) standard errors.**

| GrimAgeV2 component | Sample size | | Adjusted difference | Conventional standard errors | | Heteroskedasticity-consistent (HC3) standard errors | |
|---|---|---|---|---|---|---|---|
| | **Heterosexual** | **Sexual minority** | | **95% confidence interval** | **p-value** | **Heterosexual** | **Sexual minority** |
| **Childhood (ages 7-9 years)** | | | | | | | |
| ADM | 955 | 64 | 2.1 | −1.7-5.9 | 0.28 | −1.4-5.5 | 0.24 |
| B2M | 955 | 64 | −4,044 | −25,293-17,205 | 0.71 | −22,900-14,812 | 0.67 |
| CystatinC | 955 | 64 | −2,549 | −8,987- 3,889 | 0.44 | −9,315-4,216 | 0.46 |
| GDF15 | 955 | 64 | −4 | −35 -27 | 0.79 | −38-29 | 0.80 |
| Leptin | 955 | 64 | 39 | −505-584 | 0.89 | −552-630 | 0.90 |
| PACKYRS | 955 | 64 | −0.27 | −1.78-1.25 | 0.73 | −1.97-1.43 | 0.76 |
| PAI1 | 955 | 64 | −476 | −1,145- 193 | 0.16 | −1,149-197 | 0.17 |
| TIMP1 | 955 | 64 | −137 | −278-5 | 0.058 | −297-23 | 0.094 |
| logA1C | 955 | 64 | 0.0000 | −0.0076-0.0076 | 1.0 | −0.0087-0.0087 | 1.0 |
| logCRP | 955 | 64 | −0.007 | −0.122-0.108 | 0.91 | −0.120-0.107 | 0.91 |
| **Adolescence (ages 15-17 years)** | | | | | | | |
| ADM | 2,355 | 160 | 0.1 | −2.4 to 2.5 | 0.96 | −2.4-2.5 | 0.96 |
| B2M | 2,355 | 160 | 8,320 | −4,345-20,984 | 0.20 | −7,046-23,685 | 0.29 |
| CystatinC | 2,355 | 160 | 5,674 | 1,351-9,997 | **0.010** | 1,118-10,231 | **0.015** |
| GDF15 | 2,355 | 160 | 27 | −3-57 | 0.080 | −3-56 | 0.078 |
| Leptin | 2,355 | 160 | 116 | −224-456 | 0.50 | −243-476 | 0.53 |
| PACKYRS | 2,355 | 160 | 1.33 | 0.40-2.26 | **0.0052** | 0.27-2.38 | **0.014** |
| PAI1 | 2,355 | 160 | −92 | −472-288 | 0.63 | −457-272 | 0.62 |

| | | | | | | | |
|---|---|---|---|---|---|---|---|
| TIMP1 | 2,355 | 160 | −10 | −102-82 | 0.83 | −101-80 | 0.83 |
| logA1C | 2,355 | 160 | −0.0025 | −0.0072-0.0022 | 0.30 | −0.0076-0.0026 | 0.34 |
| logCRP | 2,355 | 160 | 0.032 | −0.040-0.104 | 0.39 | −0.041-0.105 | 0.39 |
| **Young adulthood (age 24 years)** | | | | | | | |
| ADM | 734 | 55 | −0.3 | −4.5 to 4.0 | 0.91 | −4.6 to 4.1 | 0.91 |
| B2M | 734 | 55 | −1,333 | −22,730 to 20,063 | 0.90 | −20,502 to 17,835 | 0.89 |
| CystatinC | 734 | 55 | 3,816 | −3,471 to 11,103 | 0.30 | −4,016 to 11,647 | 0.34 |
| GDF15 | 734 | 55 | 4 | −52 to 59 | 0.89 | −53 to 61 | 0.90 |
| Leptin | 734 | 55 | 58 | −519 to 634 | 0.84 | −487 to 603 | 0.83 |
| PACKYRS | 734 | 55 | 1.10 | −0.87 to 3.07 | 0.27 | −1.19 to 3.39 | 0.35 |
| PAI1 | 734 | 55 | 246 | −435 to 927 | 0.48 | −298 to 790 | 0.37 |
| TIMP1 | 734 | 55 | 98 | −66 to 262 | 0.24 | −54 to 250 | 0.20 |
| logA1C | 734 | 55 | 0.0047 | −0.0031 to 0.0124 | 0.24 | −0.0040 to 0.0133 | 0.29 |
| logCRP | 734 | 55 | 0.115 | −0.003 to 0.234 | 0.057 | −0.002 to 0.233 | 0.055 |

**Supplementary Table 4. Sensitivity analyses of differences in individual components of SystemsAge by sexual orientation identity using heteroskedasticity-consistent (HC3) standard errors.**

| GrimAgeV2 component | Sample size | | Adjusted difference | Conventional standard errors | | Heteroskedasticity-consistent (HC3) standard errors | |
|---|---|---|---|---|---|---|---|
| | **Heterosexual** | **Sexual minority** | | **95% confidence interval** | **p-value** | **95% confidence interval** | **p-value** |
| **Childhood (ages 7-9 years)** | | | | | | | |
| Blood | 955 | 64 | −1.24 | −3.37-0.88 | 0.25 | −3.39-0.91 | 0.26 |
| Brain | 955 | 64 | −3.14 | −6.45-0.17 | 0.063 | −6.09-−0.19 | **0.037** |
| Inflammation | 955 | 64 | −0.13 | −2.74-2.47 | 0.92 | −2.67-2.40 | 0.92 |
| Heart | 955 | 64 | −0.76 | −3.35-1.82 | 0.56 | −3.53-2.00 | 0.59 |
| Hormone | 955 | 64 | −1.23 | −3.26-0.80 | 0.24 | −3.19-0.73 | 0.22 |
| Immune | 955 | 64 | −0.67 | −3.82-2.47 | 0.67 | −3.50-2.16 | 0.64 |
| Kidney | 955 | 64 | −1.41 | −4.14-1.32 | 0.31 | −4.35-1.53 | 0.35 |
| Liver | 955 | 64 | −1.14 | −4.24-1.96 | 0.47 | −4.36-2.08 | 0.49 |
| Metabolic | 955 | 64 | −1.0 | −4.2-2.2 | 0.55 | −4.3-2.4 | 0.56 |
| Lung | 955 | 64 | 1.31 | −1.00-3.61 | 0.27 | −1.36-3.98 | 0.34 |
| Musculoskeletal | 955 | 64 | −2.5 | −6.0-1.1 | 0.18 | −6.0-1.1 | 0.17 |
| Age prediction | 955 | 64 | −1.33 | −3.10-0.43 | 0.14 | −3.12-0.45 | 0.14 |
| **Adolescence (ages 15-17 years)** | | | | | | | |
| Blood | 2,355 | 160 | 1.80 | 0.41-3.20 | **0.011** | 0.43-3.18 | **0.010** |
| Brain | 2,355 | 160 | 2.49 | 0.59-4.39 | **0.010** | 0.65-4.33 | **0.0080** |

| | | | | | | | |
|---|---|---|---|---|---|---|---|
| Inflammation | 2,355 | 160 | 1.98 | 0.34-3.61 | **0.018** | 0.28-3.67 | **0.022** |
| Heart | 2,355 | 160 | 1.38 | −0.19-2.96 | 0.085 | −0.26-3.02 | 0.098 |
| Hormone | 2,355 | 160 | 0.59 | −0.54-1.71 | 0.31 | −0.59-1.76 | 0.33 |
| Immune | 2,355 | 160 | 2.86 | 0.96-4.75 | **0.0031** | 0.92-4.79 | **0.0039** |
| Kidney | 2,355 | 160 | 2.26 | 0.62-3.91 | **0.0069** | 0.56-3.96 | **0.0090** |
| Liver | 2,355 | 160 | 1.85 | 0.02-3.69 | **0.048** | −0.02-3.72 | 0.052 |
| Metabolic | 2,355 | 160 | 1.6 | −0.4-3.6 | 0.11 | −0.4-3.6 | 0.11 |
| Lung | 2,355 | 160 | 1.27 | −0.20-2.74 | 0.089 | −0.17-2.71 | 0.084 |
| Musculoskeletal | 2,355 | 160 | 1.5 | −0.8-3.7 | 0.19 | −0.8-3.7 | 0.20 |
| Age prediction | 2,355 | 160 | 0.48 | −0.42-1.38 | 0.29 | −0.43-1.40 | 0.30 |
| **Young adulthood (age 24 years)** | | | | | | | |
| Blood | 734 | 55 | 1.40 | −0.79-3.59 | 0.21 | −0.69-3.49 | 0.19 |
| Brain | 734 | 55 | 0.99 | −2.07-4.05 | 0.52 | −1.99-3.97 | 0.51 |
| Inflammation | 734 | 55 | 1.95 | −0.71-4.61 | 0.15 | −0.60-4.50 | 0.13 |
| Heart | 734 | 55 | 1.63 | −1.07-4.34 | 0.24 | −1.07-4.34 | 0.24 |
| Hormone | 734 | 55 | −0.75 | −2.50-0.99 | 0.40 | −2.58-1.07 | 0.42 |
| Immune | 734 | 55 | 2.28 | −0.67-5.23 | 0.13 | −0.78-5.34 | 0.14 |
| Kidney | 734 | 55 | 1.41 | −1.15-3.97 | 0.28 | −1.15-3.98 | 0.28 |
| Liver | 734 | 55 | 0.60 | −2.34-3.53 | 0.69 | −2.50-3.69 | 0.71 |
| Metabolic | 734 | 55 | 1.7 | −1.5-5.0 | 0.30 | −1.3-4.8 | 0.26 |
| Lung | 734 | 55 | 0.69 | −1.90-3.28 | 0.60 | −2.09-3.48 | 0.63 |
| Musculoskeletal | 734 | 55 | −0.6 | −4.1-3.0 | 0.75 | −4.2-3.1 | 0.75 |
| Age prediction | 734 | 55 | −0.72 | −2.09-0.65 | 0.30 | −2.00-0.55 | 0.27 |
